# Ferroptosis-related transcriptional heterogeneity and inferred adipose immune signatures in polyendocrine metabolic ovarian syndrome

**DOI:** 10.64898/2026.12.28.777119

**Authors:** Kai Zhu, Hui Du, Jian Xu, Feilong Li, Hongli Yan

## Abstract

Polyendocrine metabolic ovarian syndrome (PMOS), formerly known as polycystic ovary syndrome (PCOS), is a heterogeneous endocrine metabolic disorder. The association between ferroptosis-related gene (FRG) expression and adipose immune heterogeneity in PMOS remains unclear. We analyzed the GSE43322 adipose tissue microarray dataset, comprising 24 women with PMOS and seven controls, using differential expression analysis, immune signature estimation, consensus clustering, and weighted gene co-expression network analysis (WGCNA). Of 259 curated FRGs, 215 were detectable, and 27 were differentially expressed (25 upregulated and 2 downregulated). ULK2 and PRKAA1 were strongly positively correlated in PMOS samples (Spearman r = 0.88, P = 1.4 × 10□□). DHEA-induced PMOS mice exhibited disrupted estrous cyclicity and ovarian morphological changes, alongside altered adipose FRG expression partially concordant with the human dataset. Exploratory FRG-based consensus clustering identified three groups (n = 8, 4, and 12); Cluster 2 exhibited relatively enriched inferred immune-cell signatures and immune-pathway scores. Subtype-versus-rest analysis identified 129, 937, and 177 differentially expressed genes, respectively. Of the Cluster 2 genes, 902 were unique to that comparison. WGCNA yielded 32 module categories, including unassigned genes, and 1,959 candidate hub genes across selected modules. Integration identified 32, 636, and 40 overlapping candidate genes in Clusters 1, 2, and 3, respectively. Cytokine-cytokine receptor interaction and chemokine signaling were among the enriched pathways in Cluster 2. These findings associate adipose FRG expression with computationally inferred immune and transcriptional heterogeneity in PMOS, providing candidate molecular networks for further investigation and independent validation.

## 1. Introduction

Polyendocrine metabolic ovarian syndrome (PMOS), formerly known as polycystic ovary syndrome (PCOS), is a heterogeneous endocrine–metabolic condition with reproductive manifestations including hyperandrogenism and ovulatory dysfunction. Its prevalence varies by diagnostic criteria and study population[1, 2]. Beyond infertility and menstrual irregularities, the condition is associated with insulin resistance, dysglycemia, dyslipidemia, and an increased burden of long-term cardiometabolic complications[3–6]. Its reproductive and metabolic sequelae also impose substantial health-care costs[3]. Reflecting this multisystem burden, a global consensus process adopted the term PMOS in 2026, with the revised name intended to foreground its endocrine and metabolic features rather than ovarian morphology alone[5–7].

Androgen excess and impaired insulin action are closely linked, although neither is uniformly present in all individuals with PMOS. A meta-analysis of euglycaemic–hyperinsulinaemic clamp studies demonstrated insulin resistance in PMOS populations beyond the contribution of adiposity alone[6]. Other clinical evidence links dynamic insulin resistance with the severity of menstrual dysfunction[8]. More recent mechanistic synthesis highlights reciprocal interactions between androgen excess, insulin signaling, and adipose tissue function[9]. These findings motivate investigation of metabolically active tissues rather than a solely ovary-centered model of disease pathophysiology.

Adipose tissue is an endocrine and immunometabolic organ involved in energy storage, adipokine secretion, extracellular-matrix remodeling, and systemic insulin sensitivity[10]. It comprises mature adipocytes, adipose stem and progenitor cells, vascular and stromal compartments, and resident or recruited immune cells. A recent single-nucleus analysis of omental visceral adipose tissue in PMOS identified a PreA2-like precursor-cell state associated with androgen excess and a subsequent Ad3-like adipocyte differentiation program; experiments implicated NR4A1, C/EBPβ, and the secreted protein THBS1 in differentiation-related impairment of insulin-stimulated glucose uptake[11]. Related cell-resolved studies also report altered adipogenesis and lipid-storage capacity in PMOS adipose tissue[12]. Together, these findings strongly implicate adipose cellular remodeling in the metabolic phenotype, while emphasizing that visceral and subcutaneous depots, and their cell mixtures, should not be treated as interchangeable.

Immune–stromal interactions within adipose tissue may contribute to chronic low-grade inflammation and metabolic dysfunction in PMOS[10, 13, 14]. Ferroptosis is a regulated, iron-dependent form of lipid-peroxidative cell death whose vulnerability is modified by cellular iron handling, antioxidant defense, and lipid metabolism. Studies involving ovarian granulosa cells have implicated NCOA4-associated ferritinophagy, MBD2-mediated GPX4 regulation, and immune-related transcriptional networks in PMOS-associated phenotypes[15–17]. These findings provide a rationale for examining ferroptosis-related transcription in PMOS; however, ovarian-cell experiments cannot establish the presence of ferroptosis in adipose tissue. Moreover, bulk-tissue expression differences in FRGs can reflect either cell-composition differences or cell-intrinsic regulation and are not themselves evidence of ferroptotic cell death.

Despite growing insight into adipocyte differentiation and metabolic dysfunction, it remains unclear whether ferroptosis-related transcriptional profiles are associated with immune-microenvironment heterogeneity in adipose tissue from individuals with PMOS. This is a distinct question from whether ferroptosis causally mediates the NR4A1-C/EBPβ-THBS1 adipocyte pathway, which has not been demonstrated. We therefore examined the historical GSE43322 adipose-tissue microarray cohort (originally labeled PCOS) to identify differential FRGs, characterize computationally inferred immune-cell and pathway signatures, and explore molecular clusters defined by FRG expression. We integrated subtype-versus-rest differential expression with weighted gene co-expression network analysis, compared selected adipose transcripts in a DHEA-induced mouse model, and retained drug-gene annotations as supplementary hypotheses. The objective was to nominate reproducible questions about adipose immune–metabolic heterogeneity for independent and functional testing, not to establish a new clinical subtype or a ferroptosis-mediated causal mechanism.

## 2. Materials and methods

### 2.1 Data source and identification of ferroptosis-related genes

The adipose-tissue microarray dataset GSE43322 was obtained from the Gene Expression Omnibus (GEO), comprising 24 women originally diagnosed with PMOS and seven controls. Expression profiles covered 16,911 mapped genes. A curated list of 259 ferroptosis-related genes (FRGs; Supplementary Table S1) was matched to the expression matrix. Protein–protein interactions among FRGs were examined using the STRING database (https://www.string-db.org/), and chromosomal distribution was visualized using RCircos in R (version 4.1.1). Differential expression between PMOS and control samples was assessed using limma; FRGs with |log□FC| > 0.5 and adjusted P < 0.05 were considered differentially expressed and visualized using volcano plots and heatmaps. Spearman rank correlation analysis was used to examine associations among differentially expressed FRGs within the PMOS group and across the full cohort.

### 2.2 DHEA-induced PMOS mouse model and experimental procedures

To corroborate our bioinformatic findings, we have also constructed PMOS mouse models. Female C57BL/6 mice (age 21 days) were purchased from Shanghai Nanfang Model Biotechnology Co., Ltd. All animals were raised at 22 □±2 □, adapted to standard laboratory conditions (12L: 12D cycle), and freely obtained rodent feed and water. At Postnatal Day 25, mice weighing from 7.0 to 10.5 g were randomly divided into two groups (n=6 per group). The control group received daily injections of sesame oil (0.1 ml per 100 g body weight), while the PMOS group was given daily subcutaneous injections of dehydroepiandrosterone (DHEA) dissolved in 0.1 ml sesame oil (6 mg per 100 g body weight). During the final two weeks of the 12-week treatment course, estrous cyclicity was monitored daily for at least 10 days. Vaginal cells were collected through saline irrigation, fixed with methanol, and then stained with 0.1% methylene blue for analysis. The stages of the estrus cycle (proestrus, estrus, metestrus and diestrus) were identified by examining the vaginal smears. Generally, proestrus is characterized by the presence of large, round nucleated cells, and estrous was characterized by an abundance of cornified cells. Both leukocytes and clusters of cornified cells indicated metestrus, and predominance of white blood cells indicated diestrus.

### 2.3 Extraction of RNA and analysis with real-time quantitative PCR (RT-qPCR)

Total RNA was isolated from the mouse white adipose tissue (WAT) using Animal Total RNA Isolation Kit (Foregene, Chengdu, China) following the instructions provided by the manufacturer. The isolated RNA was then reverse-transcribed into complementary DNA (cDNA) using the Prime Script RT Master Mix Perfect Real Time kit (TaKaRa). The mRNA levels of target ferroptosis genes were measured by RT-qPCR, employing transcribed cDNA and Power SYBR Premix ExTaq (TaKaRa). The primers were acquired from the Primer Bank or designed using Primer3 software. The relative mRNA levels of the target genes in the same sample were adjusted to account for the expression of GAPDH, and the adjusted levels were compared to the levels in control samples using the 2-ΔΔCt method. The t-test (two-tailed) was used to compare the expression differences of ferroptosis gene in WAT between PCOS mice and control mice with GraphPad Prism 9. A significance level of p < 0.05 was deemed statistically significant.

### 2.4 Computational assessment of adipose-tissue immune signatures

CIBERSORT[18], xCell[19], and single-sample gene set enrichment analysis (ssGSEA)[20] were applied to bulk microarray expression profiles to characterize the inferred immune microenvironment of adipose tissue. CIBERSORT employs a transcriptome-based deconvolution approach to estimate immune-cell composition, whereas xCell and ssGSEA generate gene signature-based enrichment scores rather than directly measured cell proportions[21]. To further characterize immune-related biological processes, 1,509 immune-related genes representing 17 pathways were obtained from the Immunology Database and Analysis Portal (ImmPort)[22], and pathway enrichment scores were calculated using ssGSEA. Additionally, the expression profiles of 17 human leukocyte antigen (HLA) genes were examined according to a previously published immune-characterization framework[23]. Associations between FRG expression and inferred immune-cell signatures, immune-related pathway scores, and HLA gene expression were evaluated using Spearman’s rank correlation analysis. Given the relatively small sample size and the large number of statistical comparisons, these analyses were considered exploratory, with false discovery rate (FDR) control recommended to account for multiple testing [24].

### 2.5 Exploratory consensus clustering of PMOS samples

The 24 PMOS samples were partitioned using the 27 differential FRGs and a partitioning-around-medoids approach implemented in ConsensusClusterPlus, with Pearson-based dissimilarity. Candidate values of k were compared using consensus matrices, cumulative distribution functions, delta-area plots, and two-dimensional sample projection. Because the same expression features were used to define and visualize the groups, separation in this projection does not provide independent validation. Cluster sizes and potential instability of the smallest cluster were explicitly considered in interpretation.

### 2.6 Identification of key molecules by co-expression network

Subtype-versus-rest differential expression was assessed using limma with |log□FC| > 0.585 and adjusted P < 0.05. KEGG pathway enrichment was performed using clusterProfiler. WGCNA was applied to the expression profiles of 16,911 genes from the 24 PMOS samples to identify co-expression modules associated with cluster membership. Within the selected modules, candidate hub genes were screened using |gene significance (GS)| > 0.5 and |module membership (MM)| > 0.6 and then intersected with the corresponding subtype-associated differentially expressed genes (DEGs). Given the sample size, module correlations and hub assignments were interpreted as exploratory.

### 2.7 Exploratory annotation of candidate gene–drug associations

A protein interaction network was constructed from the hub-DEG candidates, and network centrality was used to prioritize ten genes for downstream annotation. Existing gene–drug interaction records were compared with these candidates using DGIdb. This step identifies database-level relationships, not treatments shown to benefit PMOS; interaction type, evidence provenance, database version, and clinical relevance should be evaluated separately[25, 26].

Statistical interpretation: Nominal P values are reported where multiplicity adjustment could not be confirmed. Immune deconvolution and enrichment analyses yield estimated relative fractions or signature scores, not direct cell counts. Cluster stability and external reproducibility have not been established.

## 3. Results

### 3.1 Identification of differentially expressed ferroptosis-related genes in PMOS adipose tissue

The GSE43322 dataset comprised 31 adipose tissue samples from 24 women with PMOS and seven controls, with expression profiles covering 16,911 mapped genes. Among the 259 curated FRGs listed in Supplementary Table S1, 215 were represented in the expression matrix. Differential expression analysis identified 27 FRGs using the thresholds of |log□FC| > 0.5 and adjusted P < 0.05, including 25 upregulated and 2 downregulated genes in the PMOS group (Figure 1A). Hierarchical clustering of these genes illustrated differences in FRG expression patterns between PMOS and control samples, together with interindividual transcriptional variability within the PMOS group (Figure 1B).

**Figure 1.**
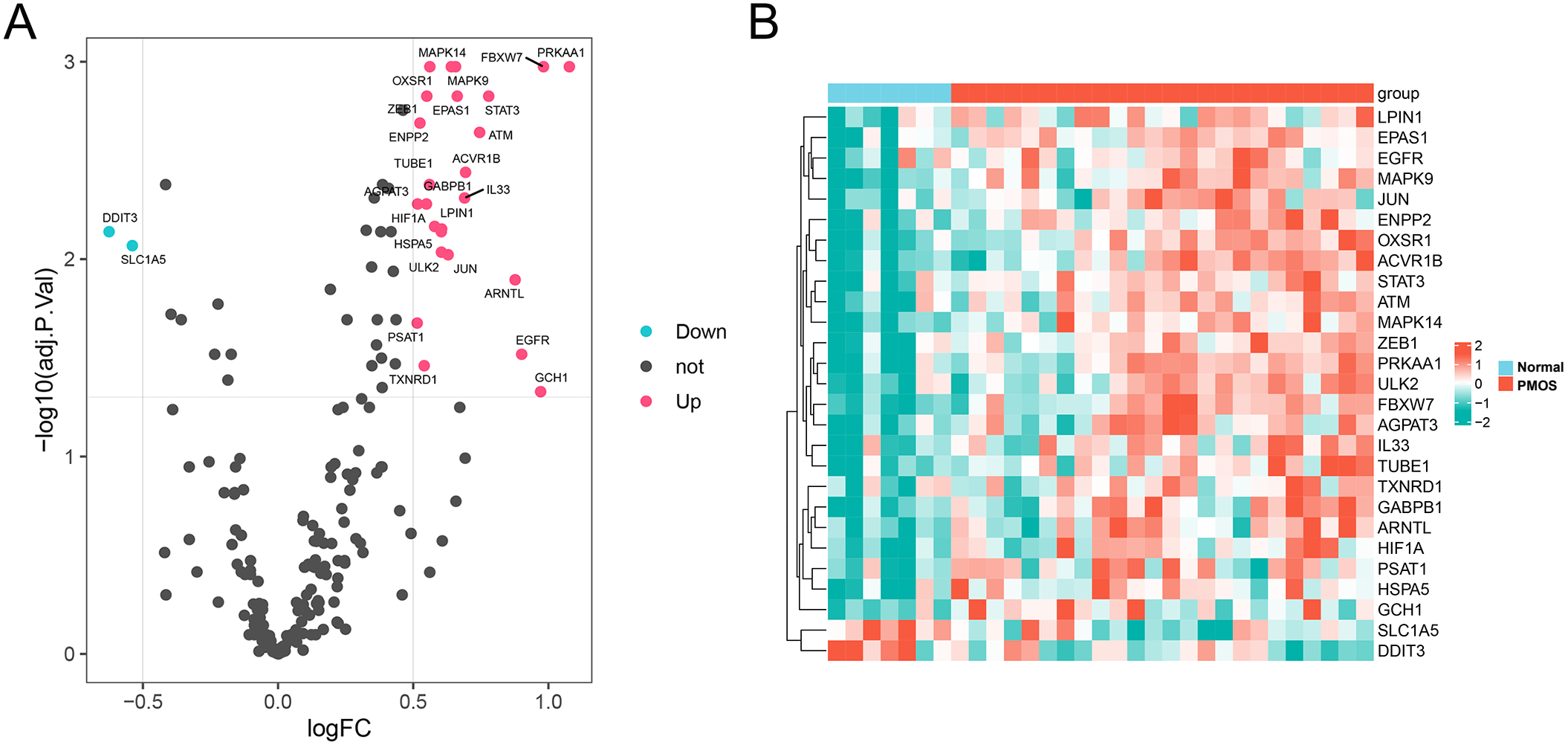
Identification of differentially expressed ferroptosis-related genes in adipose tissue from women with PMOS. (A) Volcano plot showing differentially expressed FRGs between women with PMOS (n = 24) and controls (n = 7). Red and blue dots indicate significantly upregulated and downregulated genes, respectively, while gray dots indicate genes without significant differential expression. (B) Heatmap showing the expression profiles of 27 differentially expressed FRGs across individual samples. The color gradient represents standardized gene expression levels, with red and blue-green indicating relatively higher and lower expression, respectively.

To further characterize the relationships among the differentially expressed FRGs, Spearman correlation analysis was performed. Multiple FRGs exhibited correlated expression patterns, with a particularly strong positive correlation between ULK2 and PRKAA1 in the PMOS group (r = 0.88, P = 1.4 × 10□□) and across the entire cohort (r = 0.87, P = 2.6 × 10□^1^□; Supplementary Figure S1A). The correlation P values are nominal. These findings identified a predominantly upregulated FRG expression profile and coordinated transcriptional patterns in PMOS adipose tissue.

### 3.2 Experimental evaluation of FRG expression in a DHEA-induced PMOS mouse model

To investigate whether the ferroptosis-related transcriptional alterations identified in human adipose tissue were also observed in an experimental model, we evaluated reproductive phenotypes and adipose FRG expression in DHEA-induced PMOS mice. Compared with controls, DHEA-treated mice exhibited disrupted estrous cyclicity (Figure 2A). Histological examination revealed characteristic alterations in ovarian morphology (Figure 2B), accompanied by an increased number of large antral follicles and a decreased number of corpora lutea (both P < 0.0001; Figures 2C and D). These findings supported the establishment of a PMOS-like reproductive phenotype. Subsequently, the expression of the 27 differentially expressed FRGs identified in the human dataset was examined in mouse white adipose tissue using RT-qPCR. Among these genes, 21 were significantly upregulated and two were significantly downregulated, whereas four showed no statistically significant differences between groups (Figure 2E). Notably, Slc1a5 and Ulk2 exhibited pronounced increases in expression, while Fbxw7 and Jun were downregulated. Although the overall predominance of upregulated FRGs was consistent with the human transcriptomic findings, complete gene-level concordance was not observed. Together, these results provide partial cross-species support for ferroptosis-related transcriptional alterations in adipose tissue under PMOS-associated conditions and establish a rationale for further investigating their relationships with the adipose immune microenvironment.

**Figure 2.**
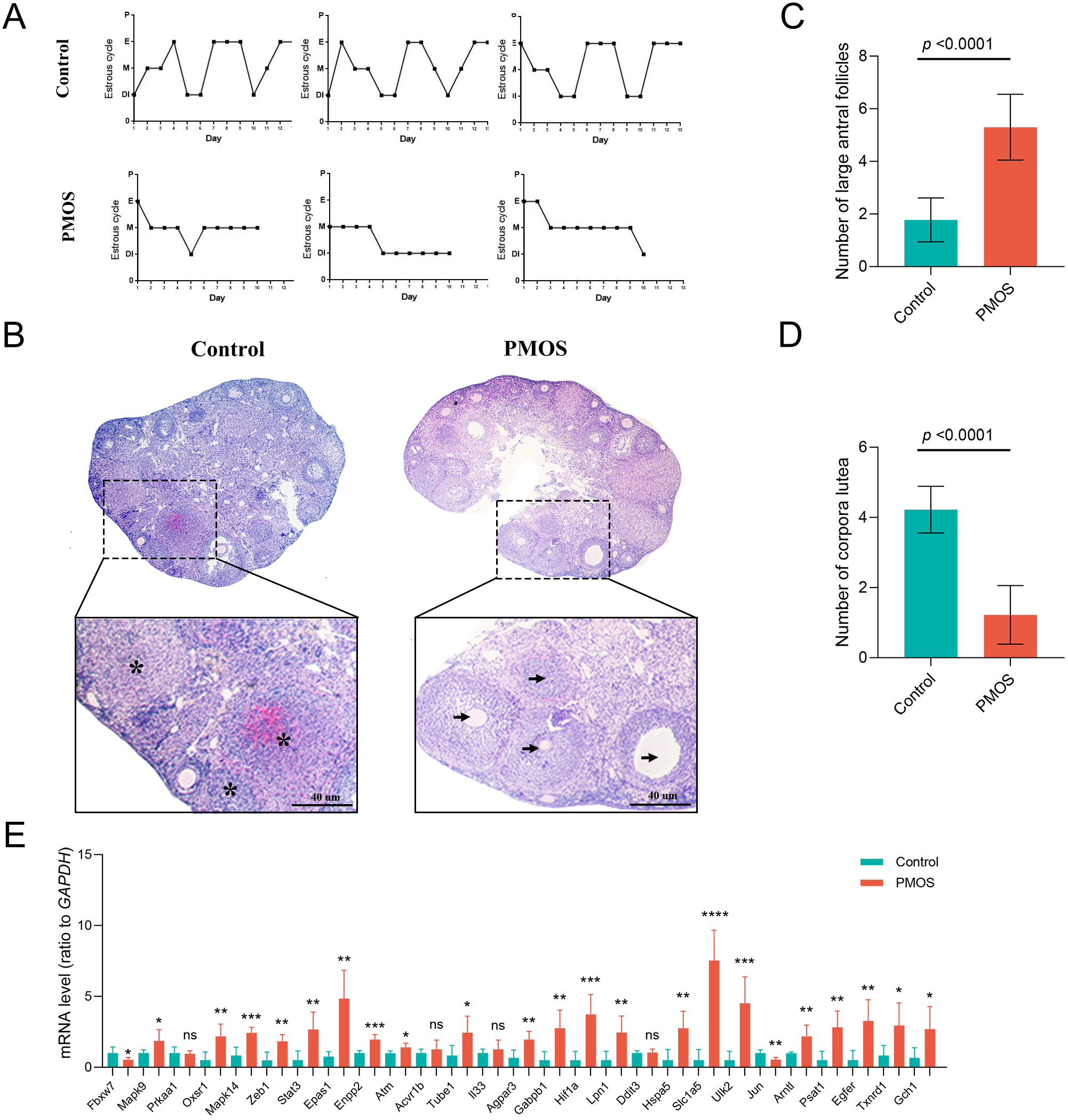
Experimental evaluation of ferroptosis-related gene expression in a DHEA-induced PMOS mouse model. (A) Representative estrous cycle profiles of control and DHEA-treated mice. (B) Representative H&E-stained ovarian sections and corresponding magnified regions. Arrows indicate ovarian follicles, and asterisks indicate corpora lutea. Scale bars, 40 μm. (C) Quantification of large antral follicles. (D) Quantification of corpora lutea. (E) Relative mRNA expression levels of 27 FRGs in adipose tissue, determined by RT-qPCR. Gene expression was normalized to GAPDH using the 2−ΔΔCt method (n = 6 per group). Statistical comparisons were performed using a two-tailed Student’s t-test. ns, not significant; P values are indicated in the corresponding panels.

### 3.3 FRG-based molecular stratification and adipose immune heterogeneity in PMOS

To investigate the relationship between FRG expression and adipose immune characteristics, immune-cell-associated signatures and immune-related gene set scores were evaluated using CIBERSORT, xCell, and ssGSEA. Conventional case–control comparisons revealed relatively limited differences in immune-associated transcriptional features. Nevertheless, correlation analyses identified notable associations between EGFR expression and γδ T-cell and cytokine-related signatures, as well as between GCH1 expression and neutrophil and interleukin receptor-related signatures (Supplementary Figures S1B–D and S2). These findings prompted further investigation of whether overall case–control comparisons might obscure immune-associated transcriptional heterogeneity within PMOS.

Consensus clustering based on the expression profiles of the 27 differentially expressed FRGs supported a three-cluster solution among the 24 PMOS samples, comprising Cluster 1 (n = 8), Cluster 2 (n = 4), and Cluster 3 (n = 12) (Figure 3A and Supplementary Figures S3A, B). Dimensionality reduction illustrated the distribution of samples across the three clusters, with the first two components accounting for 49% of the reported variance, while hierarchical visualization revealed distinct FRG expression patterns (Figures 3B and C). Comparative immune characterization revealed relatively prominent immune-associated transcriptional features in Cluster 2. CIBERSORT indicated higher estimated relative fractions of naive CD4 T cells, activated memory CD4 T cells, and neutrophils, accompanied by lower fractions of resting memory CD4 T cells and M2 macrophages (Figure 3D). Consistently, xCell and ssGSEA revealed relatively elevated enrichment scores for several B-cell, T-cell, and myeloid-cell-associated signatures in Cluster 2, although individual patterns varied across computational methods (Figures 3E and F). Further analysis of the 17 ImmPort-derived immune-related gene sets identified nine with nominal between-cluster differences, including cytokines, cytokine receptors, chemokines, chemokine receptors, interferons, interleukin receptors, and T-cell receptor signaling (Figure 3G). Cluster 2 exhibited relatively elevated scores for several cytokine- and chemokine-related gene sets. Collectively, these findings highlighted an exploratory FRG-defined subgroup characterized by relatively enriched immune-associated transcriptional signatures, providing a rationale for subsequent functional enrichment and co-expression network analyses.

**Figure 3.**
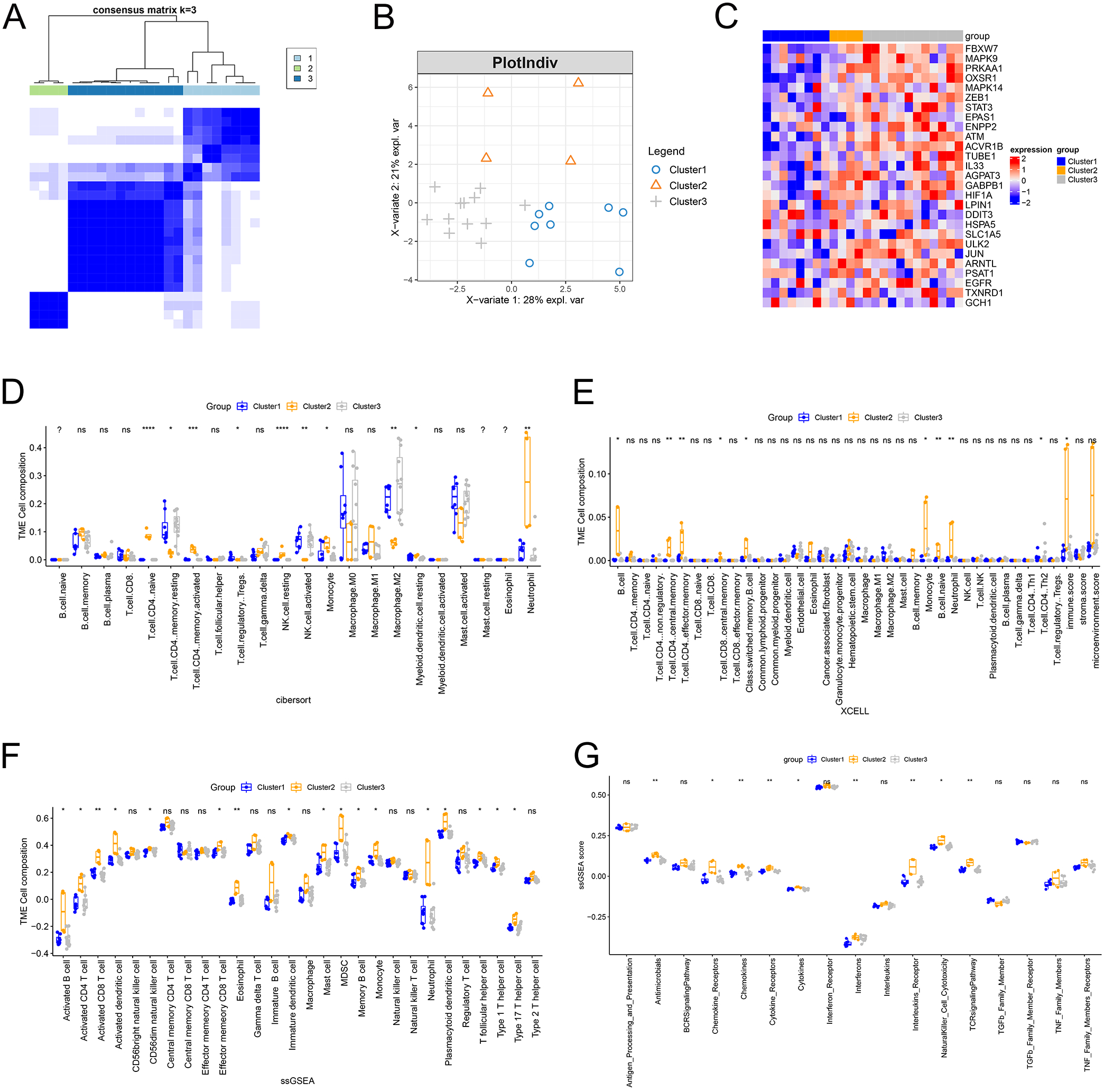
Identification of ferroptosis-related molecular subtypes and their distinct immune signatures in PMOS adipose tissue. (A) Consensus clustering matrix of 24 PMOS samples based on the expression profiles of 27 differentially expressed ferroptosis-related genes (FRGs), showing the three-cluster solution (k = 3). (B) Two-dimensional representation of the distribution of samples across the three FRG-defined clusters, with the first two components explaining 28% and 21% of the total variance, respectively. (C) Heatmap showing the expression profiles of the 27 FRGs across the three FRG-defined clusters. (D) Comparison of estimated relative immune-cell fractions among the three clusters using CIBERSORT. (E) Comparison of cell type-associated enrichment scores estimated using xCell. (F) Comparison of immune-cell-associated enrichment scores calculated using ssGSEA. (G) Comparison of enrichment scores for 17 ImmPort-derived immune-related gene sets among the three clusters. Cluster 1, Cluster 2, and Cluster 3 comprised 8, 4, and 12 samples, respectively. All immune-cell characteristics and immune-related gene set scores were computationally inferred from bulk adipose tissue transcriptomic profiles rather than directly measured. ns, not significant.

### 3.4 Functional characterization and identification of candidate subtype-associated genes

Given the distinct immune-associated transcriptional features observed among the three FRG-defined clusters, we performed differential expression, functional enrichment, and weighted gene co-expression network analyses to further characterize their molecular heterogeneity. Using |log□FC| > 0.585 and adjusted P < 0.05, cluster-versus-rest comparisons identified 129, 937, and 177 DEGs for Clusters 1, 2, and 3, respectively, of which 68, 902, and 101 were exclusive to their respective DEG lists (Figure 4A and Table 1). KEGG enrichment analysis identified one enriched pathway for Cluster 1 and 74 for Cluster 2, whereas no pathway met the enrichment threshold for Cluster 3. Notably, Cluster 2-associated DEGs were enriched in both immune-related and metabolic pathways, including cytokine–cytokine receptor interaction, chemokine signaling, AMPK signaling, and regulation of lipolysis in adipocytes (Figure 4B).

**Figure 4.**
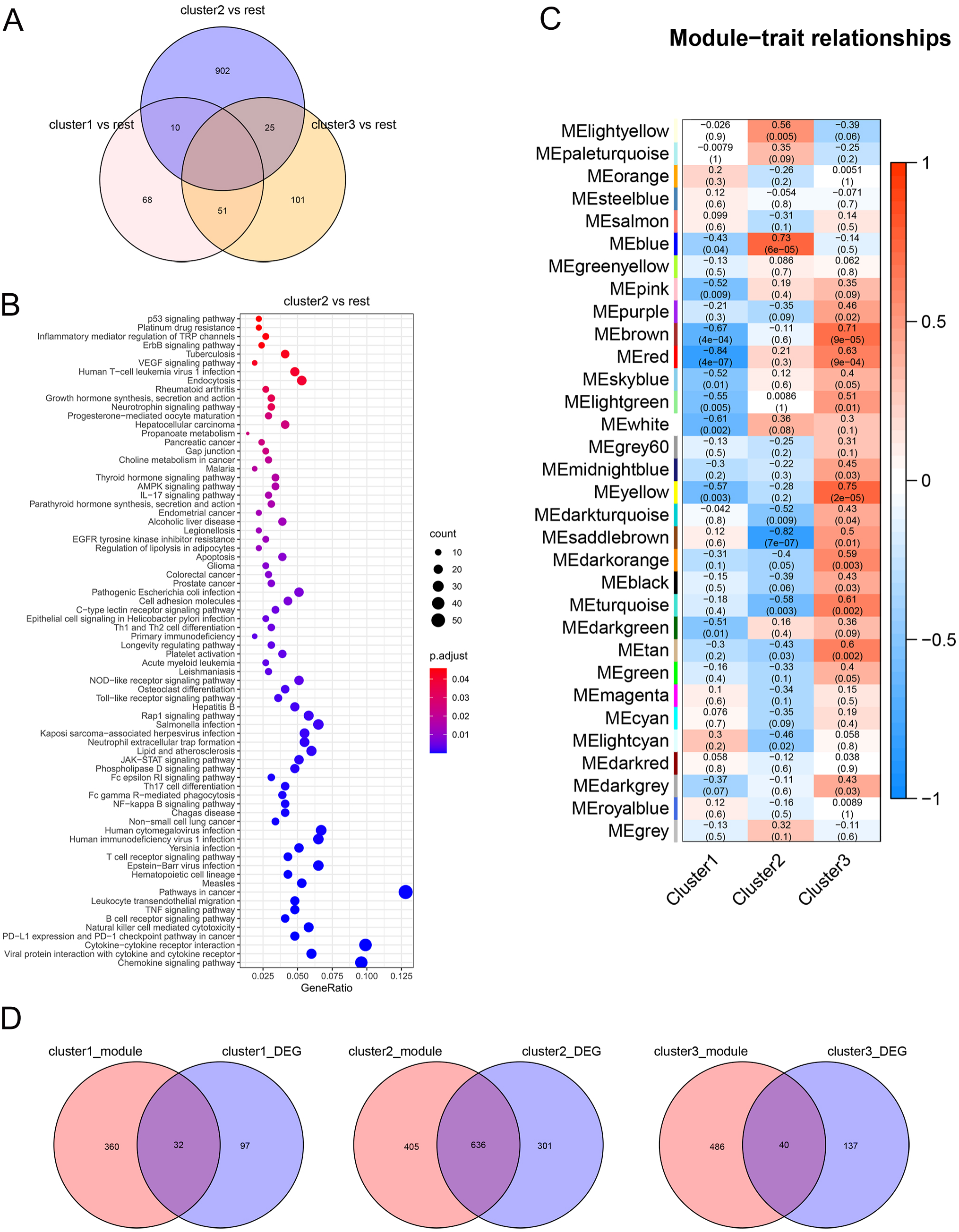
Functional characterization and identification of candidate subtype-associated genes in PMOS. (A) Venn diagram of DEGs identified in the three cluster-versus-rest comparisons; numbers denote genes exclusive to each contrast or shared between contrasts. (B) KEGG pathway enrichment of Cluster 2-associated DEGs. The x-axis indicates the gene ratio, dot size denotes the number of enriched genes, and color represents the adjusted P value. (C) Heatmap of WGCNA module–cluster correlations. Each cell displays the correlation coefficient and nominal P value in parentheses; color represents the direction and magnitude of the correlation. The grey category represents unassigned genes. (D) Venn diagrams of intersections between candidate module hub genes and corresponding subtype-associated DEGs.

To identify coordinated transcriptional networks associated with the three clusters, WGCNA was performed on 16,911 genes across the 24 PMOS samples. A soft-thresholding power of β = 5 yielded 32 module categories, including the grey category of unassigned genes (Supplementary Figures S3C, D). Module–cluster correlation analysis revealed a negative association between the red module and Cluster 1 (r = −0.84, P = 4 × 10□□). Cluster 2 was negatively associated with the saddlebrown module (r = −0.82, P = 7 × 10□□) and positively associated with the blue module (r = 0.73, P = 6 × 10□□), whereas the yellow module was positively associated with Cluster 3 (r = 0.75, P = 2 × 10□□; Figure 4C). Applying the thresholds of |GS| > 0.5 and |MM| > 0.6 identified 1,959 candidate hub genes, comprising 392, 1,041, and 526 genes associated with Clusters 1, 2, and 3, respectively. Integration with the corresponding subtype-associated DEGs yielded 32, 636, and 40 overlapping genes, accounting for 708 cluster-level candidate entries (Figure 4D and Table 1). Notably, Cluster 2 accounted for 89.8% of these entries. Subsequent protein-protein interaction network analysis prioritized ten centrally connected genes, eight of which had annotated drug–gene associations in DGIdb, yielding 24 drug-gene entries (Supplementary Table S2).

Collectively, these exploratory findings highlighted Cluster 2 as a transcriptionally distinct subgroup within the discovery cohort and identified candidate molecular networks associated with immune signaling and metabolic regulation in PMOS.

## 4. Discussion

The present study links ferroptosis-related transcriptional alterations in adipose tissue to immune and molecular heterogeneity in PMOS. Three findings are particularly noteworthy. First, we identified 27 differentially expressed FRGs in human adipose tissue, with a predominance of upregulated genes that was partly reproduced in DHEA-induced PCOS mice. Second, although conventional case-control comparisons revealed relatively limited differences in inferred immune signatures, FRG-based stratification identified a subgroup with more prominent immune-associated transcriptional features. Third, integration of differential expression, pathway enrichment, and co-expression network analyses highlighted immune and metabolic processes in this subgroup. The innovation of this study lies in examining ferroptosis-related transcription as a dimension of adipose immunometabolic heterogeneity, complementing the traditional ovarian focus of PCOS research and the renewed emphasis on systemic metabolism reflected in PMOS terminology [1, 5, 7].

Adipose tissue is increasingly recognized as an important site of metabolic dysfunction in PMOS. Androgen excess and insulin resistance may interact with abnormalities in adipocyte differentiation, lipid storage, adipokine secretion, and inflammatory signaling [6, 9, 10]. Previous ferroptosis-related investigations in PMOS have predominantly focused on ovarian granulosa-cell dysfunction, altered iron metabolism, and impaired follicular development [16, 17, 27, 28]. Our findings extend this research perspective to adipose tissue. The mouse experiments showed predominantly increased FRG expression, with 21 genes upregulated and two downregulated at the reported significance threshold. This overall pattern resembled the human transcriptomic findings, although individual gene responses differed. The accompanying reproductive phenotypes support the relevance of the animal model, rather than demonstrating a ferroptosis-dependent mechanism. Importantly, increased FRG expression can reflect altered susceptibility to lipid peroxidation, metabolic adaptation, or protective responses against oxidative stress, and should not be equated with increased ferroptotic cell death.

The coordinated expression of *ULK2* and *PRKAA1* provides a focused hypothesis linking adipose energy metabolism to ferroptosis-related regulation. *PRKAA1* encodes the α1 catalytic subunit of AMP-activated protein kinase (AMPK), whereas *ULK2* participates in nutrient-responsive autophagy [29, 30]. Experimental studies have shown that AMPK regulates autophagy through ULK1 phosphorylation and can suppress ferroptosis by restricting fatty acid biosynthesis [31, 32]. Conversely, autophagic ferritin degradation can increase iron availability and promote ferroptosis under certain conditions [33]. These observations highlight the context-dependent relationships among energy sensing, autophagy, and lipid peroxidation, which are particularly relevant to adipocytes given their lipid turnover and mitochondrial activity [34]. In our mouse model, *Ulk2* expression increased, whereas *Prkaa1* did not differ significantly. This incomplete concordance is informative: co-expression in human tissue need not imply a uniform response to androgen exposure or direct regulation between the two genes. The enrichment of AMPK signaling in Cluster 2 further motivates investigation of this network, without establishing AMPK activity or a causal AMPK–*ULK2* pathway.

The immune analyses provide an additional perspective on PMOS heterogeneity. Although relatively few immune-associated signatures differed in the overall case–control comparison, *EGFR* expression was negatively associated with γδ T-cell and cytokine-related signatures, whereas *GCH1* expression was positively associated with neutrophil and interleukin receptor-related signatures. These associations suggest that FRG expression may covary with different aspects of adipose immune biology, even when group-average differences are limited. Stratification by FRG expression highlighted Cluster 2, which exhibited relatively enriched signatures associated with several T-cell, B-cell, and myeloid populations. Previous studies have linked adipose macrophage and T-cell characteristics to inflammatory signaling and insulin resistance [35–38]. Our observations are consistent with the possibility that immune and metabolic transcriptional states vary among individuals with PMOS. However, computational enrichment scores cannot resolve the cellular origin of these associations, and the detected correlations may partly reflect differences in tissue composition or clinical characteristics.

The integrated analysis strengthened the biological focus of this exploratory subgroup. Cluster 2 exhibited 937 differentially expressed genes and 74 enriched pathways; 636 genes overlapped with selected module hub genes, representing the largest of the three cluster-level intersections. Cytokine–cytokine receptor interaction and chemokine signaling were enriched alongside AMPK signaling and regulation of lipolysis in adipocytes. The combination of these pathways suggests a direction for studying immune–metabolic interactions rather than interpreting the subgroup solely as an inflammatory phenotype. Recent work by Feng et al. [11] linked androgen excess to NR4A1-associated precursor-cell remodeling and C/EBPβ-dependent adipocyte differentiation, with THBS1 contributing to impaired insulin responsiveness. Our study complements this cellular mechanism by highlighting additional redox-associated and immune-transcriptional features that may accompany adipose remodeling. Evidence that obesity-associated macrophages can influence adipose progenitor-cell ferroptosis further supports the biological plausibility of immune–stromal interactions [39]. Whether such interactions converge with the androgen-driven differentiation pathway in PMOS remains an open mechanistic question.

The principal translational value of these findings is the prioritization of candidate genes and biological processes for subsequent investigation. Rather than defining a clinical subtype, FRG-based stratification offers a molecular approach to exploring differences in metabolic and inflammatory characteristics that may not be captured by reproductive phenotypes alone. In independent cohorts with detailed metabolic phenotyping, the candidate networks could be examined in relation to insulin sensitivity, androgen status, and adipose tissue function. Cell-resolved studies may help determine whether relevant transcripts originate predominantly from adipocytes, progenitor cells, or immune cells. The database-derived drug–gene associations are supplementary leads for experimental evaluation, not evidence of therapeutic efficacy in PMOS.

Several limitations warrant consideration. The small discovery cohort, particularly Cluster 2 (n = 4), restricts cluster stability and generalizability, and the downstream analyses use the same samples as the clustering analysis. Potential confounding by clinical characteristics and adipose depots, together with multiple comparisons, requires careful evaluation. Bulk expression and inferred immune signatures cannot establish cell-specific regulation or direct immune-cell abundance. Moreover, the mouse RT-qPCR data support transcriptional alterations but do not demonstrate functional ferroptosis. Replication in independent cohorts, cell-resolved analyses, and functional evaluation of lipid peroxidation, iron handling, and insulin responsiveness will be necessary to establish the biological and clinical significance of the proposed immunometabolic relationships.

## 5. Conclusion

In this exploratory analysis of adipose tissue from individuals diagnosed with PCOS (now termed PMOS), ferroptosis-related expression differences were associated with heterogeneous computationally inferred immune signatures. A three-cluster solution highlighted a small subgroup with enriched immune-related features, and network analyses prioritized candidate associated genes. Together with recent cell-resolved evidence implicating abnormal adipocyte differentiation in PMOS metabolic dysfunction, these findings underscore the value of adipose tissue as a site for future investigation. Independent cohort replication, cell-resolved analyses, metabolic phenotyping, and direct assays of ferroptosis are needed before causal links or therapeutic relevance can be inferred.

## Author Statement

KZ substantially contributed to the conception of the work. KZ and HD contributed to the data analysis. KZ wrote the manuscript. JX and FL helped to conduct animal experiments. HY drafted and revised the manuscript. All authors read and approved the final manuscript.

## Data availability statement

The original microarray dataset is available from the NCBI Gene Expression Omnibus under accession GSE43322. The FRG input list and candidate gene–drug annotations are supplied in the accompanying spreadsheets. Analysis scripts, software and database versions, preprocessing details, and mouse-level quantitative data should be deposited or supplied to enable full reproducibility.

## Figure Legends

**Supplementary Figure S1. Correlations among ferroptosis-related genes and their associations with adipose immune-cell signatures in PMOS**.

(A) Correlation matrix of 27 differentially expressed FRGs in all samples (upper triangle) and PMOS samples (lower triangle), with representative scatterplots of ULK2 and PRKAA1. (B) Comparison of immune-cell-associated enrichment scores using ssGSEA. (C) Comparison of xCell enrichment scores (left) and CIBERSORT-estimated immune-cell fractions (right). (D) Correlations between FRG expression and inferred immune-cell signatures, with representative associations involving EGFR and GCH1.

**Supplementary Figure S2. Immune-related gene set enrichment and its associations with ferroptosis-related gene expression in PMOS**.

(A) Comparison of ssGSEA enrichment scores for 17 ImmPort-derived immune-related gene sets between PMOS and control samples. (B) Correlations between FRG expression and immune-related gene set scores, with representative associations involving EGFR and GCH1.

**Supplementary Figure S3. Consensus clustering and weighted gene co-expression network construction**.

(A) Cumulative distribution function (CDF) curves for different cluster numbers. (B) Relative changes in the area under the CDF curves. (C) Scale-free topology fit and mean connectivity across soft-thresholding powers, with β = 5 selected. (D) Hierarchical gene clustering dendrogram showing co-expression module assignments.

## Table Legends

**Table 1. Identification of candidate subtype-associated genes through integrated differential expression and weighted gene co-expression network analyses**.

Summary of subtype-associated DEGs, candidate WGCNA module hub genes, and their intersections. Hub genes were selected using |GS| > 0.5 and |MM| > 0.6. Subtype-associated DEGs were obtained by comparing each FRG-defined cluster with the remaining PMOS samples using |log□FC| > 0.585 and adjusted P < 0.05. The cluster-level hub gene counts sum to 1,959, and the three intersection counts sum to 708; the latter is not a verified deduplicated gene count.

**Supplementary Table S1. List and annotation of ferroptosis-related genes included in the transcriptomic analysis**.

List of 259 ferroptosis-related genes used for the initial screening analysis, including gene symbols and available gene annotation information. This gene set served as the reference for identifying differentially expressed FRGs in adipose tissue from women with PMOS.

**Supplementary Table S2. Predicted drug–gene associations for candidate subtype-associated genes in PMOS**.

List of candidate subtype-associated genes and corresponding compounds identified through drug–gene interaction analysis. The table summarizes potential molecular targets and associated compounds as a resource for subsequent experimental investigation.

