## Supplementary figures and images for "Ferroptosis-related transcriptional heterogeneity and inferred adipose immune signatures in polyendocrine metabolic ovarian syndrome"

### Supplementary Figure S1

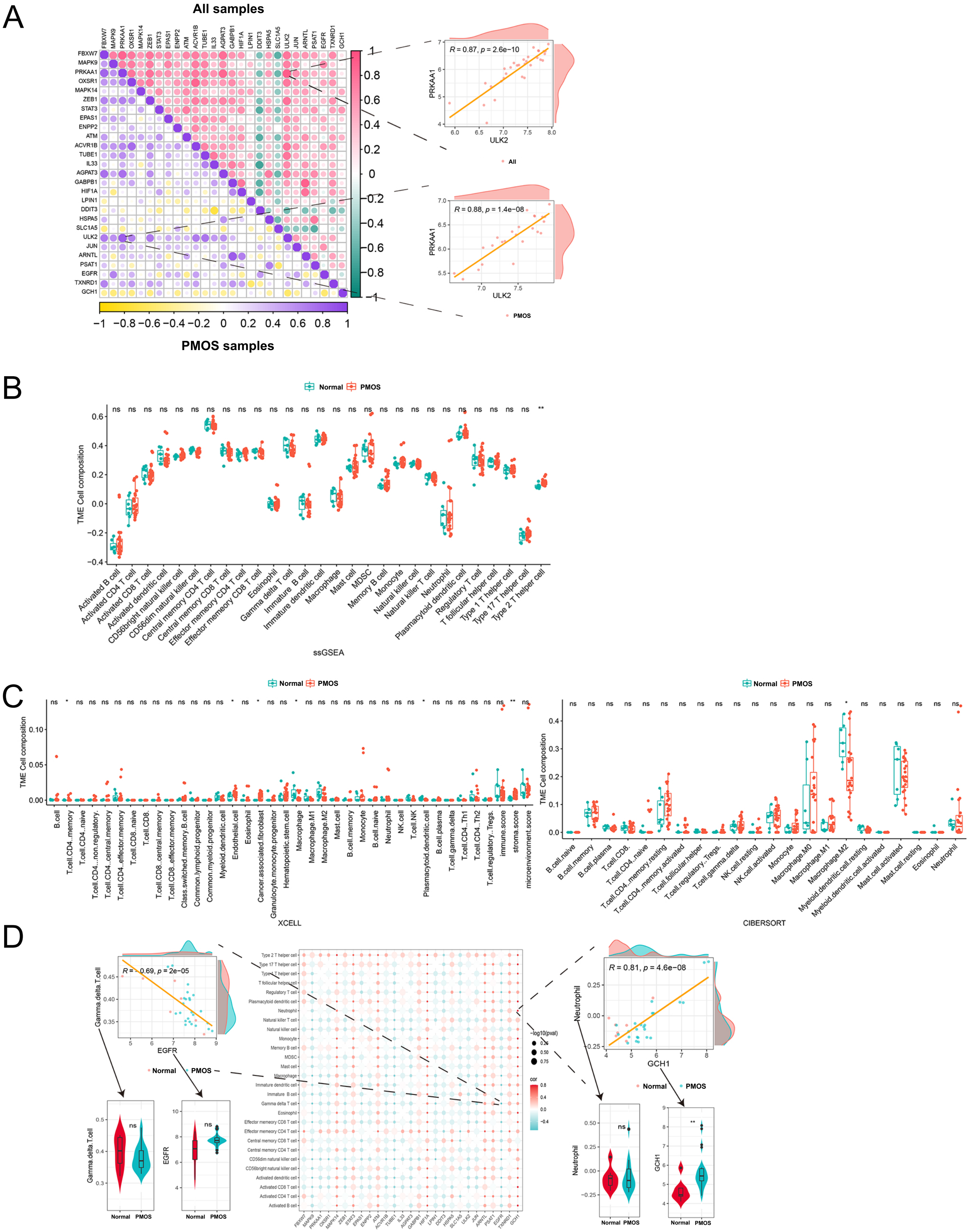

A
All samples
FBXW7 MAPK9 PRKAA1 OXSR1 MAPK14 ZEB1 STAT3 EPAS1 ENPP2 ATM ACVR1B TUBE1 IL33 AGPAT3 GABPB1 HIF1A LPIN1 DDIT3 HSPA5 SLC1A5 ULK2 JUN ARNTL PSAT1 EGFR TXNRD1 GCH1
FBXW7
MAPK9
PRKAA1
OXSR1
MAPK14
ZEB1
STAT3
EPAS1
ENPP2
ATM
ACVR1B
TUBE1
IL33
AGPAT3
GABPB1
HIF1A
LPIN1
DDIT3
HSPA5
SLC1A5
ULK2
JUN
ARNTL
PSAT1
EGFR
TXNRD1
GCH1
1 0.8 0.6 0.4 0.2 0 −0.2 −0.4 −0.6 −0.8 −1
−1 −0.8 −0.6 −0.4 −0.2 0 0.2 0.4 0.6 0.8 1
PMOS samples
R = 0.87, p = 2.6e−10
PRKAA1
7 6 5 4
6.0 6.5 7.0 7.5 8.0
ULK2
All
R = 0.88, p = 1.4e−08
PRKAA1
7.0 6.5 6.0 5.5
7.0 7.5
ULK2
PMOS
B
Normal PMOS
TME Cell composition
0.6 0.4 0.2 0.0 −0.2 −0.4
ns ns ns ns ns ns ns ns ns ns ns ns ns ns ns ns ns ns ns ns ns ns ns ns ns ns ns **
Activated B cell
Activated CD4 T cell
Activated CD8 T cell
Activated dendritic cell
CD56bright natural killer cell
CD56dim natural killer cell
Central memory CD4 T cell
Central memory CD8 T cell
Effector memeory CD4 T cell
Effector memeory CD8 T cell
Eosinophil
Gamma delta T cell
Immature  B cell
Immature dendritic cell
Macrophage
Mast cell
MDSC
Memory B cell
Monocyte
Natural killer cell
Natural killer T cell
Neutrophil
Plasmacytoid dendritic cell
Regulatory T cell
T follicular helper cell
Type 1 T helper cell
Type 17 T helper cell
Type 2 T helper cell
ssGSEA
C
Normal PMOS
TME Cell composition
0.10 0.05 0.00
ns * ns ns ns ns ns ns ns ns ns ns ns ns * ns * ns ns * ns ns ns ns ns ns ns ns ns * ns ns ns ns ns ns ** ns
B.cell
T.cell.CD4..memory
T.cell.CD4..naive
T.cell.CD4...non.regulatory.
T.cell.CD4..central.memory
T.cell.CD4..effector.memory
T.cell.CD8..naive
T.cell.CD8.
T.cell.CD8..central.memory
T.cell.CD8..effector.memory
Class.switched.memory.B.cell
Common.lymphoid.progenitor
Common.myeloid.progenitor
Myeloid.dendritic.cell
Endothelial.cell
Eosinophil
Cancer.associated.fibroblast
Granulocyte.monocyte.progenitor
Hematopoietic.stem.cell
Macrophage
Macrophage.M1
Macrophage.M2
Mast.cell
B.cell.memory
Monocyte
B.cell.naive
Neutrophil
NK.cell
T.cell.NK
Plasmacytoid.dendritic.cell
B.cell.plasma
T.cell.gamma.delta
T.cell.CD4..Th1
T.cell.CD4..Th2
T.cell.regulatory..Tregs.
immune.score
stroma.score
microenvironment.score
XCELL
Normal PMOS
TME Cell composition
0.4 0.3 0.2 0.1 0.0
ns ns ns ns ns ns ns ns ns ns ns ns ns ns ns * ns ns ns ns ns ns
B.cell.naive
B.cell.memory
B.cell.plasma
T.cell.CD8.
T.cell.CD4..naive
T.cell.CD4..memory.resting
T.cell.CD4..memory.activated
T.cell.follicular.helper
T.cell.regulatory..Tregs.
T.cell.gamma.delta
NK.cell.resting
NK.cell.activated
Monocyte
Macrophage.M0
Macrophage.M1
Macrophage.M2
Myeloid.dendritic.cell.resting
Myeloid.dendritic.cell.activated
Mast.cell.activated
Mast.cell.resting
Eosinophil
Neutrophil
CIBERSORT
D
R = - 0.69, p = 2e−05
Gamma.delta.T.cell
0.45 0.40 0.35
5 6 7 8 9
EGFR
Normal PMOS
Gamma.delta.T.cell
0.5 0.4 0.3
ns
Normal PMOS
EGFR
10 8 6 4
ns
Normal PMOS
Type 2 T helper cell
Type 17 T helper cell
Type 1 T helper cell
T follicular helper cell
Regulatory T cell
Plasmacytoid dendritic cell
Neutrophil
Natural killer T cell
Natural killer cell
Monocyte
Memory B cell
MDSC
Mast cell
Macrophage
Immature dendritic cell
Immature  B cell
Gamma delta T cell
Eosinophil
Effector memeory CD8 T cell
Effector memeory CD4 T cell
Central memory CD8 T cell
Central memory CD4 T cell
CD56dim natural killer cell
CD56bright natural killer cell
Activated dendritic cell
Activated CD8 T cell
Activated CD4 T cell
Activated B cell
FBXW7 MAPK9 PRKAA1 OXSR1 MAPK14 ZEB1 STAT3 EPAS1 ENPP2 ATM ACVR1B TUBE1 IL33 AGPAT3 GABPB1 HIF1A LPIN1 DDIT3 HSPA5 SLC1A5 ULK2 JUN ARNTL PSAT1 EGFR TXNRD1 GCH1
−log10(pval)
0.25
0.50
0.75
cor
0.8 0.4 0.0 −0.4
R = 0.81, p = 4.6e−08
Neutrophil
0.25 0.00 −0.25
4 5 6 7 8
GCH1
Normal PMOS
Neutrophil
0.50 0.25 0.00 −0.25
ns
Normal PMOS
GCH1
9 8 7 6 5 4
**
Normal PMOS

### Supplementary Figure S2

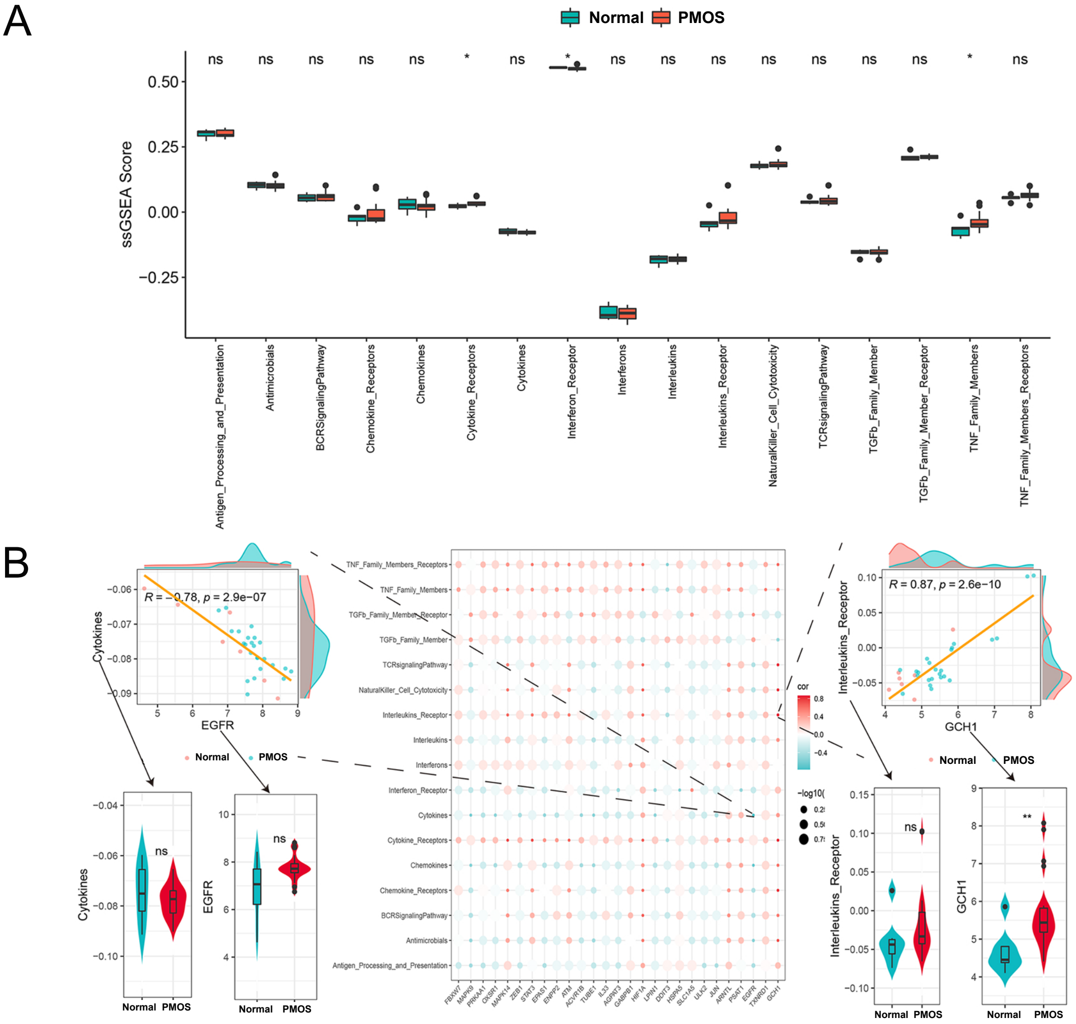

A
Normal
PMOS
ssGSEA Score
0.50
0.25
0.00
−0.25
ns ns ns ns ns * ns * ns ns ns ns ns ns ns * ns
Antigen_Processing_and_Presentation
Antimicrobials
BCRSignalingPathway
Chemokine_Receptors
Chemokines
Cytokine_Receptors
Cytokines
Interferon_Receptor
Interferons
Interleukins
Interleukins_Receptor
NaturalKiller_Cell_Cytotoxicity
TCRsignalingPathway
TGFb_Family_Member
TGFb_Family_Member_Receptor
TNF_Family_Members
TNF_Family_Members_Receptors
B
Cytokines
−0.06
−0.07
−0.08
−0.09
$R = -0.78, p = 2.9e-07$
5 6 7 8 9
EGFR
Normal
PMOS
Cytokines
−0.04
−0.06
−0.08
−0.10
ns
Normal
PMOS
EGFR
10
8
6
4
ns
Normal
PMOS
TNF_Family_Members_Receptors
TNF_Family_Members
TGFb_Family_Member_Receptor
TGFb_Family_Member
TCRsignalingPathway
NaturalKiller_Cell_Cytotoxicity
Interleukins_Receptor
Interleukins
Interferons
Interferon_Receptor
Cytokines
Cytokine_Receptors
Chemokines
Chemokine_Receptors
BCRSignalingPathway
Antimicrobials
Antigen_Processing_and_Presentation
FBXW7
MAPK9
PRKAA1
OXSR1
MAPK14
ZEB1
STAT3
EPAS1
ENPP2
ATM
ACVR1B
TUBE1
IL33
AGPAT3
GABPB1
HIF1A
LPIN1
DDIT3
HSPA5
SLC1A5
ULK2
JUN
ARNTL
PSAT1
EGFR
TXNRD1
GCH1
cor
0.8
0.4
0.0
−0.4
−log10(
0.2
0.5
0.7
Interleukins_Receptor
0.10
0.05
0.00
−0.05
$R = 0.87, p = 2.6e-10$
4 5 6 7 8
GCH1
Normal
PMOS
Interleukins_Receptor
0.15
0.10
0.05
0.00
−0.05
−0.10
ns
Normal
PMOS
GCH1
9
8
7
6
5
4
**
Normal
PMOS

### Supplementary Figure S3

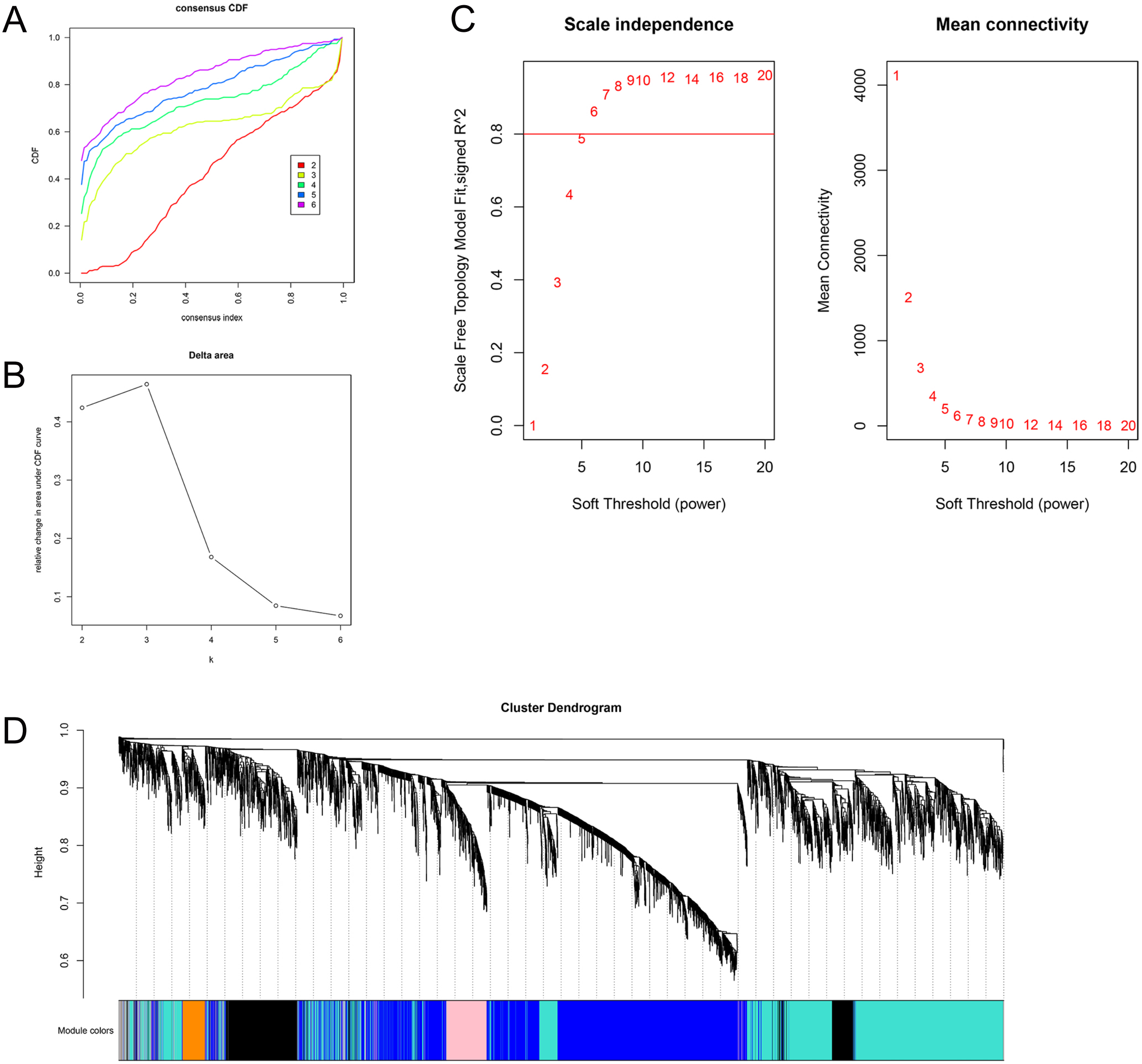

A
consensus CDF
CDF
1.0
0.8
0.6
0.4
0.2
0.0
0.0 0.2 0.4 0.6 0.8 1.0
consensus index
2
3
4
5
6
B
Delta area
relative change in area under CDF curve
0.4
0.3
0.2
0.1
2 3 4 5 6
k
C
Scale independence
Scale Free Topology Model Fit,signed R^2
0.8
0.6
0.4
0.2
0.0
1 2 3 4 5 6 7 8 9 10 12 14 16 18 20
5 10 15 20
Soft Threshold (power)
Mean connectivity
Mean Connectivity
4000
3000
2000
1000
0
1 2 3 4 5 6 7 8 9 10 12 14 16 18 20
5 10 15 20
Soft Threshold (power)
D
Cluster Dendrogram
Height
1.0
0.9
0.8
0.7
0.6
Module colors
