## Supplementary material for "Ferroptosis-related transcriptional heterogeneity and inferred adipose immune signatures in polyendocrine metabolic ovarian syndrome": Table 1

| Subtypes | Modules  (gene number) | the module hub genes | Module specific DEGs | Intersection of module specific DEGs and module hub genes |
| --- | --- | --- | --- | --- |
| Cluster1 | red（808） | 392 | Cluster1 vs rest（129） | 32 |
| Cluster2 | saddlebrown（118）  blue（2264） | saddlebrown （78）  blue（963） | Cluster2 vs rest（937） | 636 |
| Cluster3 | yellow（1122） | 526 | Cluster3 vs rest（177） | 40 |

Table 1: Number of genes within the module and filtered data
